# Replicability and reliability of multiparametric, quantitative BOLD

**DOI:** 10.64898/2026.12.17.774834

**Authors:** Samira Epp, Sara Monti, Antonia Bose, Haniyeh Siavashi, Gabriel Castrillón, Christine Preibisch, Valentin Riedl

## Abstract

Multiparametric quantitative BOLD (mqBOLD) imaging estimates the cerebral metabolic rate of oxygen (CMRO_2_) from maps of cerebral blood flow (CBF) and oxygen extraction fraction (OEF) without the need for tracers or gas challenges. However, the reliability, replicability and robustness of its parameters are largely unknown. Using five datasets, we assessed replicability across independent cohorts with an identical set-up (N = 80), test–retest reliability within the same participants (N = 23), and robustness across scanners and sequence choices (N = 15 and N = 10). Absolute values and regional patterns were comparable across the three datasets with an identical set-up (ρ = 0.84–0.96), except for a small OEF offset in one dataset. Within-session reliability was excellent (median regional ICC 0.82–0.91) and between-day reliability modest to good (0.54–0.68). Across scanners and protocols, regional similarity decreased (average ρ for R2’, CBF, and OEF = 0.40– 0.73), likely reflecting differences in ASL and T2-mapping sequences, whereas absolute CMRO_2_ values were not comparable across sites. Our prior finding of sign discordance between ΔBOLD- and ΔCMRO_2_ during task processing was replicated, yet more robustly for BOLD-negative responses. We found discordance in 6% of BOLD-positive and 59% of BOLD-negative voxels in the replication dataset, and estimated measurement noise of 6% and 14%, respectively, based on our previously published results. mqBOLD thus provides reliable parameters within a scanner and protocol, whereas absolute values across sites depend on the acquisition and require harmonized protocols. The decoupling of ΔBOLD and ΔCMRO_2_ in BOLD-negative regions is not attributable to measurement noise and was replicated in an independent dataset. Overall, these findings support mqBOLD as a reliable tool for quantifying hemodynamic and metabolic signals at rest and during tasks, including in patient groups where such alterations may be the primary focus, provided that the acquisition is harmonized and that effects exceed the measurement noise.

## INTRODUCTION

Functional neuroimaging, particularly functional magnetic resonance imaging (fMRI), measures brain activity based on the link between neuronal activity and its coupling to hemodynamic responses and metabolism (Hoge & Pike, 2001; Magistretti & Pellerin, 1999). Before blood-oxygenation-level-dependent (BOLD) fMRI (Ogawa et al., 1990, 1993), positron emission tomography (PET) was used to assess brain activity through glucose or oxygen consumption. However, measuring the cerebral metabolic rate of oxygen (CMRO_2_) with PET is invasive and complex. It requires the injection of oxygen-15-labeled water and inhaling oxygen-15-labeled oxygen, which has a short half-life of about two minutes (Fox & Raichle, 1986; Mintun et al., 1984). The PET method yields maps of cerebral blood flow (CBF) and oxygen extraction fraction (OEF), which are then combined using Fick’s principle to calculate CMRO_2_ .

This same physiological principle underlies multiparametric quantitative BOLD (mqBOLD) imaging, which also uses Fick’s principle to integrate CBF and OEF maps. Unlike PET, mqBOLD leverages MRI to acquire these parameters, using less invasive procedures. CMRO_2_ can be measured using MRI based on respiratory challenges (Blockley et al., 2013; Chen et al., 2022), but also via gas-free alternatives. The latter include susceptibility-based methods (Cho et al., 2018; Junghun Cho et al., 2021; Zhang et al., 2015), and quantitative BOLD approaches based on R2′ (reversible transverse relaxation) mapping, which are less invasive and easier to apply. Among them, mqBOLD stands out as the most widely adopted technique, as highlighted in a recent meta-analysis by Alzaidi et al. (Alzaidi et al., 2024).

Although mqBOLD is more complex and time-consuming than conventional fMRI BOLD imaging, it offers key advantages. It provides quantitative signals, allowing interpretation of baseline values and comparisons across regions or subjects. Its components—cerebral blood volume, oxygen extraction, and blood flow—are physiologically meaningful and individually interpretable, enabling detailed comparisons in cases of vascular abnormalities or altered reactivity (Aitken et al., 2020; Göttler et al., 2019; Kaczmarz et al., 2021; Preibisch et al., 2017; Wiestler et al., 2016). This granularity is crucial in patient studies, allowing differentiation of changes in blood flow, volume, oxygen extraction, or consumption during rest and tasks. In contrast, standard fMRI BOLD signals capture only relative task-related changes or functional connectivity patterns and cannot distinguish between metabolic and hemodynamic origins. This limitation has increased interest in methods with biophysically interpretable parameters. In clinical research, especially psychiatry, metabolic and hemodynamic alterations may not just explain BOLD differences—they may be the primary focus. A comprehensive, interdisciplinary approach including brain and systemic metabolism is essential to understand complex disorders (Andreazza et al., 2025). Quantitative functional neuroimaging is well-positioned to uncover these mechanisms.

The first step in considering these quantitative measures as interpretable biophysical parameters is assessing their reliability, replicability, and robustness. The primary aim of this study was to evaluate the test-retest reliability of mqBOLD-derived parameters across repeated measurements and the regional replicability across different datasets, scanners, and sequence settings and conditions. Second, reliability and replicability determine which conclusions drawn from quantitative maps can be trusted. In our previous study (Epp, Castrillón, et al., 2026), task-related CMRO_2_ changes in BOLD-negative regions were absent despite clear negative BOLD signals, and BOLD and CMRO_2_ changes had opposite signs in a substantial fraction of voxels, which canonical neurovascular coupling does not predict. Based on voxel-wise variability of CMRO_2_ across participants, concern has been raised that these findings could largely arise from statistical uncertainty in CMRO_2_ (Goltermann et al., 2026). We therefore used our test–retest data to estimate how much sign-discordance measurement noise alone would produce, and tested whether the task effects would replicate in an independent dataset acquired with a different scanner, site, and protocol.

## METHODS

### Datasets

#### Dataset 1 (DS1)

This dataset stems from a recent publication of our group (Epp, Castrillón, et al., 2026). We included a subgroup of 30 healthy subjects (17 women, 13 men; mean age 30.4 ± 8.0 y) from whom resting-state data were measured, plus task data (calculation task) from all subjects. Data were acquired in the afternoon to evening, between 1:30 and 8 p.m.

#### Dataset 2 (DS2, stability dataset)

This dataset has not been published yet. It includes resting-state data of 23 healthy subjects (13 women, 10 men; mean age 25.5±4.0 y). Subjects underwent the same scans twice within each scanning session and were scanned on two different days (average interval = 10 days, max interval = 28 days, and min interval = 1 day). Data were acquired in the early morning, between 6 and 8:30 a.m.

#### Dataset 3 (DS3)

This dataset is included in a recent preprint of our group (Bose et al., 2024). It consists of resting-state data from 27 healthy subjects (all men; mean age 24.0±2.3 y). Data were acquired in the early morning, between 7:30 and 9:30 a.m.

#### Dataset 4 (DS4)

This dataset is included in a recent preprint of our group (Epp, Bose, et al., 2026). It includes resting-state data from 15 healthy subjects (9 women, 6 men; mean age 35.2±11.4 y). Data were acquired in the morning to early afternoon, between 9:20 a.m. and 2 p.m.; one subject was acquired at 5 p.m.

#### Dataset 5 (DS5)

This dataset has not been published yet. It includes resting-state and task data (calculation task) from 10 healthy subjects (4 women, 6 men; mean age 31.3y). Data were acquired from midday to the afternoon, between 11 a.m. and 5 p.m. In contrast to the other datasets, this dataset did not include a dynamic-susceptibility-contrast (DSC) scan, no contrast agent was injected, and no hematocrit was measured. Hematocrit was set to 38% for women and 42% for men, and arterial oxygen concentration to 98%, the average values for dataset 1. Average CBV maps from dataset 1 (for rest and calc conditions) were used to calculate OEF.

For an overview of the datasets and their respective data collection parameters, please refer to Table 1. Further details, such as inclusion criteria for participants and study setup, can be found in the source publications. Datasets 1, 2, and 3 were acquired at TUM Universitätsklinikum, on an Elition upgrade of a 3T Philips Ingenia MR scanner (Philips Healthcare, Best, The Netherlands), using a 32-channel head-neck coil. For some analyses, we pooled datasets 1-3, referred to as ‘pooled data’, resulting in a total of 80 participants (30 women, mean age 28.3 ± 7.1 y, 50men, mean age 25.9 ± 5.2 y). Dataset 4 was acquired on a 3T Biograph PET-MR scanner (Siemens, Erlangen, Germany), using a 16-channel phase-array head-neck coil. Dataset 5 was acquired at Erlangen Universitätsklinikum, on a 3T Siemens Magnetom Cima.X scanner (Siemens, Erlangen, Germany) with a 64-channel head-neck coil. In the resting-state condition, which we acquired for all participants, they were shown a white fixation cross on a black screen. Datasets 1 and 5 additionally include task data from a self-paced calculation task; for a description see (Epp, Castrillón, et al., 2026). Participants from datasets 1-4 gave informed written consent to procedures approved by the Ethics Review Board of the Klinikum Rechts der Isar, Technical University of Munich, participants of dataset 5 gave informed written consent to procedures approved by the Ethics Review Board of the Universitätsklinikum of the Friedrich-Alexander-University (FAU), Erlangen.

**Table 1.** Datasets overview.

| **Dataset** | **Sample size**<br>**F/M** | **Age in years**<br>**Mean (SD)** | **Daytime of scanning**<br>**Mean (SD)** | **Conditions** | **Scanner**<br>**(all 3T)** | **Coil** |
|---|---|---|---|---|---|---|
| DS1 | 17/13 (subsample) | 30.4 (7.8) | 3:36 p.m. (1:59h) | Rest (fixcross),<br>Calc | Philips Elition | 32 channel head-neck |
| DS2 | 13/10 | 25.5 (3.8) | 7:08 a.m. (0:39h) | Rest (fixcross) | Philips Elition | 32 channel head-neck |
| DS3 | 0/27 | 24.0 (2.3) | 8:18 a.m. (0:32h) | Rest (fixcross) | Philips Elition | 32 channel head-neck |
| DS4 | 9/6 | 35.1 (11.0) | 10:33 a.m. (2:15h) | Rest (fixcross) | Siemens Biograph | 16 channel head-neck |
| DS5 | 4/6 | 31.3 (7.3) | 12:57 p.m. (1:34h) | Rest (fixcross),<br>Calc | Siemens Magnetom Cima.X | 64 channel head-neck |

### Data acquisition

Blood samples (only for datasets 1-4) were taken via a venous catheter by a medical doctor to measure hemoglobin, hematocrit (Hct), and creatinine, ensuring normal kidney function. Arterial oxygen saturation was measured (only datasets 1-4) via a pulse oximeter. Participants in datasets 2, 3, and 4 were instructed to fast and not to consume caffeine for at least 6 hours beforehand. Participants in datasets 1 and 5 did not receive instructions concerning fasting and caffeine intake. MRI acquisition parameters were identical for **DS1-3**, acquired on the same (Philips) scanner and research site:

#### Multi-echo spin-echo T2 mapping

3D gradient spin echo (GRASE) readout as described previously by our group (Kaczmarz et al. 2020) with 8 echoes of even-spaced echo times (TE): TE1 = ΔTE = 16ms; TR=251; readout duration = 128ms; α=90°; voxel size 2×2×3.3mm3; 30-35 slices; total acquisition time = 2:28min.

#### Multi-echo gradient-echo T2* mapping

12 echoes, TE1 = ΔTE = 5ms; TR=2229ms; readout duration = 60ms; α=30°; voxel size 2×2×3mm3; gap 0.3mm; 30-35 slices; as described previously by our group (Hirsch et al., 2014; Kaczmarz, Hyder, et al., 2020). Correction for magnetic background gradients with a standard sinc-Gauss excitation pulse (Baudrexel et al., 2009; Hirsch & Preibisch, 2013); acquisition of half- and quarter-resolution data in k-space center for motion correction (Nöth et al., 2014); total acquisition time = 6:08min.

#### Pseudo-continuous arterial spin labeling (pCASL)

following Alsop et al. (2015) and as implemented by our group (Göttler et al., 2019; Kaczmarz, Hyder, et al., 2020). Post-labeling delay 1800ms, label duration 1800ms; 4 background suppression pulses; 2D EPI readout; TE=11ms; TR=4500ms; α=180°; 20 slices; EPI factor 29; acquisition voxel size 3.28x3.5x6.0mm^3^; gap 0.6mm; 39 dynamics plus one proton density-weighted M0 scan; total acquisition time = 6:00min.

#### Dynamic susceptibility imaging (DSC)

as described previously by our group (Hedderich et al., 2019). Single-shot GRE-EPI; EPI factor 49; 80 dynamics; TR = 2.0s; α=60°; acquisition voxel size 2×2×3.5mm3; 30-35 slices. Injection of gadolinium-based contrast agent as a bolus after 5 dynamics, 0.1ml/kg, minimum 6ml, maximum 8ml per injection, flow rate: 4ml/s, additionally flushing with 25ml NaCl; total acquisition time = 2:49min.

#### Dataset 4

was acquired on a Siemens Biograph scanner and differed in the following parameter settings: T2 mapping: 2D turbo spin echo sequence; TR=4870ms; T2* mapping: TE1 = 6ms, ΔTE = 2340ms, 1 concatenation, correction for magnetic background gradients with a standard exponential excitation pulse. pCASL: TE = 22.12ms, TR = 4600ms, acquisition voxel size: 3x3x6mm^3^ plus 0.6mm gap, 24 slices, EPI factor: 31, 30 dynamic scans; DSC: EPI-factor 128, TR = 1890ms, α=70°, 27 slices.

#### Dataset 5

was acquired on a Siemens Magnetom scanner at a different research facility and differed in all sequence settings, as we implemented a protocol with optimized, matched voxel resolution and replaced the single-PLD 2D pCASL with a multi-PLD 3D pCASL sequence. Resting-state and calculation-task data were acquired in separate runs of each sequence, and within the fMRI BOLD sequence in 30sec blocks, 4 repetitions.

#### Multi-echo spin-echo T2 mapping

GRASE readout with 10 echoes of evenly spaced echo times (TE): TE1 = ΔTE = 11.52 ms; TR = 351 ms; readout duration = 115.2 ms; voxel size 2×2×2.2 mm^3^; 48 slices; EPI factor 3; GRAPPA acceleration 2 × 2 (in-plane × slice); total acquisition time = 3:50 min.

#### Multi-echo gradient-echo T2* mapping

2D readout with 10 echoes, TE1 = ΔTE = 5 ms; TR = 2580 ms; readout duration = 50 ms; α = 30°; voxel size 2×2×2 mm^3^; gap 0.4 mm; 48 slices; GRAPPA acceleration 2. Correction for magnetic background gradients and an additional half-resolution scan (50% phase resolution) acquired for motion correction; total acquisition time = 5:13 min.

#### Pseudo-continuous arterial spin labeling (pCASL)

3D GRASE readout and 12 inversion times (800, 1200, 1600, 2000, 2400, 2800, 3200, 3630 and 4060 ms, with 3200, 3630, 4060 ms acquired twice); including an M0 scan; maximum labeling duration 1960 ms; gray–white matter background suppression; TE = 21.8 ms; TR = 4370 ms; turbo factor 10; EPI factor 31; 3 segments; GRAPPA acceleration 2; 24 slices (25% slice oversampling); acquisition voxel size 4×4×4.4 mm^3^, interpolated to 2×2×4.4 mm^3^; total acquisition time = 5:36 min.

#### BOLD fMRI

3D EPI with CAIPIRINHA (acceleration factor 6: 2 in the phase-encoding direction × 3 in the slice direction); TR = 1932 ms per volume (32.2 ms per shot); TE = 23 ms; α = 15°; partial Fourier 7/8; EPI factor 24; voxel size 2×2×2.2 mm^3^; 88 sagittal slices; 125 volumes; total acquisition time = 4:08 min.

#### Anatomical data

with a T1-weighted MPRAGE with voxel size 0.7×0.7×0.9 mm^3^; TR = 2000 ms; TE = 2.41 ms; TI = 920 ms; α = 9°; GRAPPA 2; 4:24 min.

### Image preprocessing and parameter calculation

We calculated all quantitative parameter maps for every dataset using an in-house pipeline based on Matlab scripts and SPM12 (Wellcome Trust Centre for Neuroimaging, UCL, London, UK). All quantitative data were preprocessed and analyzed following the mqBOLD approach (Christen et al., 2012; Yablonskiy & Haacke, 1994), as previously implemented by our group and described in detail in Fig. 1 and in previously published manuscripts (Epp, Bose, et al., 2026; Epp, Castrillón, et al., 2026; Hirsch et al., 2014; Hirsch & Preibisch, 2013; Kaczmarz et al., 2020; Kluge et al., 2016); the mqBOLD pipeline can be downloaded here: https://gitlab.lrz.de/nmrm_lab/public_projects/mq-bold. In short, T2 and T2* parameter maps were obtained from the multi-echo T2 and T2* data by monoexponential fitting (Hirsch et al., 2014; Kaczmarz et al., 2020; Preibisch et al., 2008); CBV maps were calculated from the DSC data via full integration of the leakage-corrected ΔR2*-curves after contrast agent injection (Hedderich et al., 2019; Kluge et al., 2016) and OEF was calculated from R2’ and CBV maps. CBF maps were calculated as described in (Alsop et al., 2015), scaled via a proton-density weighted image; CBF maps for datasets 1-4 were analyzed via the mqBOLD pipeline; CBF maps for DS5 were processed via the oxford_asl library (FSL v6.0.7.16), via BASIL, fitting the Buxton kinetic model voxelwise, and calibrated against M0. Finally, CMRO_2_ maps were calculated by combining all parameter maps via Fick’s principle. All parameter maps were calculated in subject space and co-registered to the first echo of the T2 data, which is called the ‘native space’ throughout the manuscript. Any normalization into MNI space was performed afterward.

**Figure 1.**
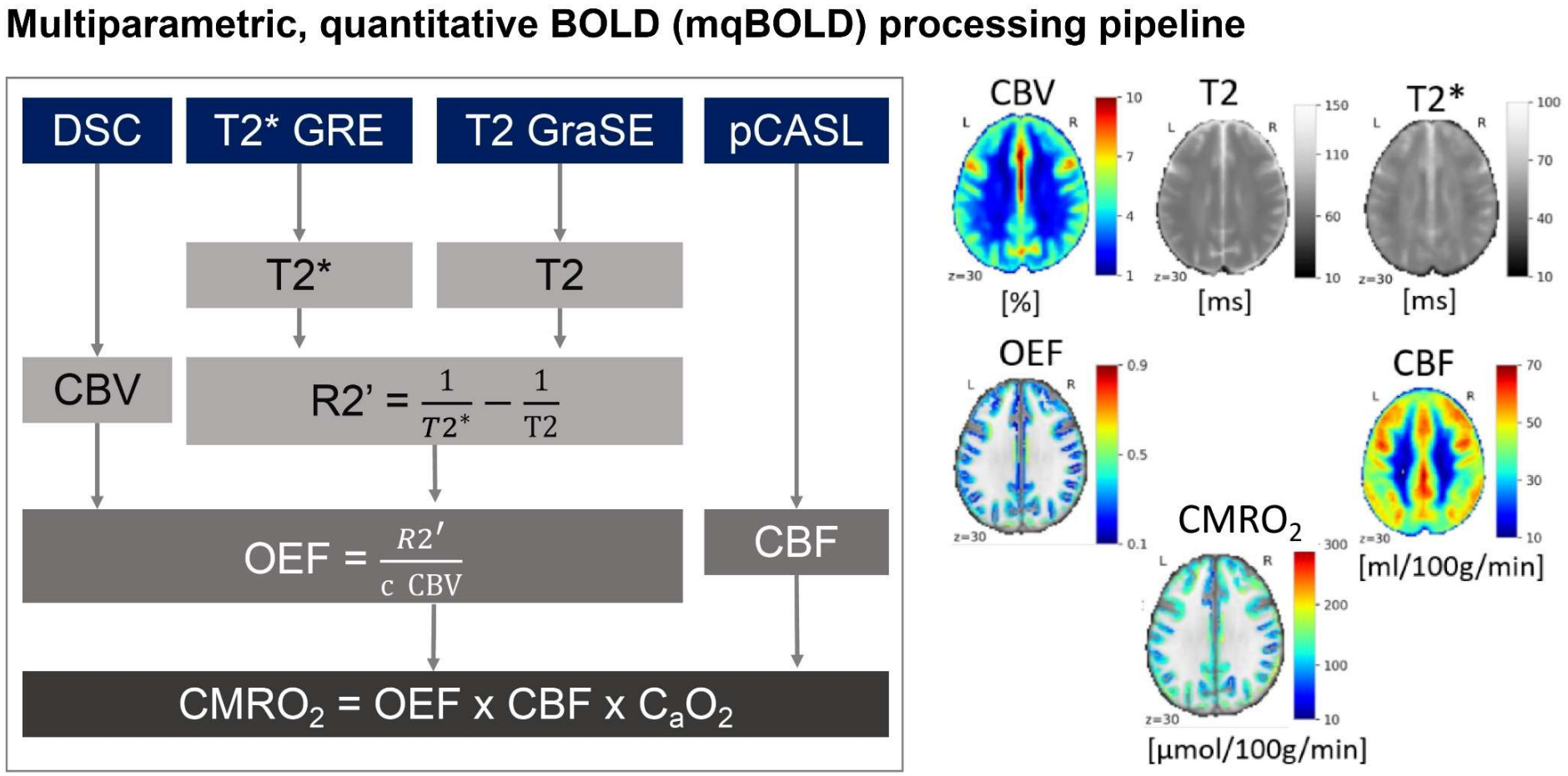
mqBOLD processing and average parameter maps. T2 and T2* maps were obtained by monoexponential fitting of multi-echo data. Total CBV was derived from dynamic susceptibility contrast imaging via leakage-corrected ΔR2* curves, and OEF from R2′ and CBV, with c = γ · 4/3 · π · Δχ0 · hct · B0. CBF was quantified from pseudo-continuous arterial spin labeling. Finally, CMRO_2_ was calculated from CBF, OEF, and C_a_O_2_, the oxygen-carrying capacity of hemoglobin, calculated as C_a_O_2_ = 0.334 · Hct · 55.6 · O_2_ sat, with O_2_ sat being the oxygen saturation measured by a pulse oximeter for datasets 1-4 and assumed to be 98% for dataset 5.

### Masking and ROI definition

All analyses were performed in the subjects’ native T2 space, after gray-matter masking (probability > 50%), and applying the following thresholds on the individual parameter maps: T2 > 90ms (CSF-influenced areas), R2’ > s^-1^ (susceptibility-influenced areas), CBV > 10% (containing larger veins/arteries), T2* > 90ms (CSF-influenced areas), OEF > 0.9 (oxygen extraction around or over 100% is physiologically not plausible) and CBF > 90ml/100g/min (only for DS1-3). We then co-registered Glasser’s 360 parcellations atlas (Glasser et al., 2016) into each subject’s native T2 space. Within each region, extreme individual values were first removed across participants using a modified z-score based on the median absolute deviation (|z_MAD| > 3.5). Zero and non-finite values were treated as missing. We then took the median across participants within each dataset, region, and parameter, keeping only regions with valid values in at least 50% of participants and more than 15 valid voxels. The limbic network (as defined by (Yeo et al., 2011)) was excluded due to signal loss in the orbitofrontal and temporal pole regions, leaving 332–337 regions.

### Statistical analyses

#### Between-dataset comparisons

To obtain one grey-matter value per participant, we took the median across all Glasser ROIs, per parameter. To test for differences between datasets, we fitted a separate analysis of covariance (ANCOVA) for each parameter, with dataset as the factor and sex, age, and scan time of day (in minutes) as covariates. We assessed the dataset effect using type II sums of squares and applied the Holm correction across the five parameters. Post hoc, we compared all pairs of datasets on their covariate-adjusted means, correcting for multiple comparisons with the Holm method. The significance level was α = 0.05. Analyses were performed in Python using statsmodels [0.14.6]. The effects of the covariates (age, sex, and scan time) were assessed using F-tests from the same models (type II sums of squares), but not adjusted for multiple comparisons.

#### Spatial replicability

To assess whether regional patterns were reproduced across datasets, we correlated the regional group maps (vector of Glasser ROIs) between every pair of datasets with Spearman’s rank correlation (ρ), separately for each parameter. CBV was available only for DS1–4. Neighboring brain regions tend to have similar values (spatial autocorrelation), which inflates standard p-values, so we tested significance with a spin test (Alexander-Bloch et al., 2018), using 1000 random rotations. Region centroids from the volumetric Glasser atlas were projected onto a sphere for each hemisphere and randomly rotated, with the rotation mirrored for the right hemisphere. Two-sided spin-test p-values were FDR-corrected across all 46 comparisons.

#### Task replicability

We compared the group-level calculation-versus-rest maps of dataset 1 (N = 30) and dataset 5 (N = 10). First-level contrast estimates (calc vs. rest; spatial smoothing 5 mm FWHM) were transformed from each participant’s T1w space to MNI152NLin2009cAsym space (2 mm) via fMRIPrep-derived transforms applied with ANTs (antsApplyTransforms). Statistical maps were thresholded at Z > 2.5 and cluster-corrected at p < 0.05 using Gaussian random field theory, with image smoothness estimated from the data (FSL smoothest and cluster). These masks were applied to across-subjects averaged CBF and CMRO_2_ maps. On the individual level in native space, we used first-level general linear model z-maps (z>2.5) for BOLD as masks for OEF, CBF and CMRO_2_ .

#### Intraclass correlation coefficient (ICC)

Test–retest reliability was assessed in DS2. For each participant, session and run, we extracted the median parameter value within each valid region of the Glasser multimodal parcellation, for CMRO_2_, OEF, CBF, R2′ and T2* (mqBOLD-masked maps). Voxels with a value of exactly zero (outside the mask) or non-finite values were treated as missing. Reliability was quantified with the two-way random-effects, absolute-agreement, single-measure intraclass correlation coefficient (ICC(2,1); “ICC2” in the python package “Pingouin”), computed separately for each parameter and region, with 95% confidence intervals from Pingouin. The within-session ICC compared rest 1 with rest 2. To obtain one estimate per region, we pooled the two sessions: each participant–session pair formed one target with two measurements (rest 1, rest 2), and the ICC was calculated across all pooled targets. Only participants with finite values in all four acquisitions (both runs on both days) were included for a given region, and regions with complete data in fewer than 50% of participants were excluded. We summarised the regional ICCs for each parameter as the median and interquartile range (Q1–Q3) across all valid regions; regions with non-finite ICC were excluded, and so were those with an ICC of exactly zero. Within-session ICCs were computed only for parameters with two runs per session (CMRO_2_, OEF, CBF, R2′, T2*). The between-day ICC compared session 1 with session 2. For parameters with two runs per session, we computed the ICC for all four run pairings (rest 1 or rest 2 of day 1 against rest 1 or rest 2 of day 2) and summarized them per region as the mean, median and standard deviation across the four pairings. T2 and CBV were acquired only in rest 1, so a single ICC (day 1 rest 1 against day 2 rest 1) was computed for them. The same complete-case rule and the 50% region criterion were applied, using all measurements needed for the parameter. The same logic was applied for voxel-wise ICC values within task-positive and task-negative BOLD regions.

#### Simulation of measurement noise under canonical neurovascular coupling

To test whether measurement error alone could produce the observed sign discordance between ΔBOLD and ΔCMRO_2_, we simulated a population in which every subject was canonically coupled by construction. For each voxel in the calc vs. rest PLS mask, obtained from DS1, a noise-free BOLD response was drawn so that the noisy group median matched the empirical median (separately for positive- and negative-BOLD voxels). A flow–metabolism coupling ratio n = ΔCBF/ΔCMRO_2_ was drawn from a truncated gamma prior (n = 1 + Gamma(3, 0.5), n ≤ 10), restricted to values compatible with the BOLD response within CBF changes of −15% to +35%. ΔCBF and ΔCMRO_2_ were then obtained by solving the Davis model exactly (α = 0.38, β = 1.3, M = 0.11). This guarantees positive n and same-sign BOLD and CMRO_2_ changes in every voxel and subject. To represent biological variability in response amplitude, each simulated subject received a lognormal gain (CV = 0.20) on ΔCBF and ΔCMRO_2_, with BOLD re-derived through the Davis model, so subjects remained concordant. Measurement noise was derived from our test–retest data (n = 23, resting state, within-session voxelwise ICC) for CBF and OEF. Given the observed between-subject SD of baseline CBF (7.2 ml/100 g/min) and OEF (0.04), the SD of measurement error was σ = SD·√(1 − ICC) and the true between-subject SD was SD·√ICC. Noise was added independently to baseline, task CBF, and OEF; ΔCMRO_2_ was recomputed as CBF × OEF, and BOLD noise was added with a constant SD of 0.20%. For each of 500 simulated experiments with 30 subjects, we took the voxelwise median across subjects and counted voxels whose BOLD and CMRO_2_ medians had opposite signs, separately for positive- and negative-BOLD voxels. We compared the empirical discordance rates with the simulated distribution (mean and 95% interval).

## RESULTS

To evaluate the use of mqBOLD–derived maps as quantitative markers of energy metabolism, we assessed their variability using three key metrics: replicability across independent cohorts using identical setup, test-retest reliability within the same subjects across resting-state parameter maps, and robustness across scanners and sequence choices. We also estimated measurement noise in task changes and the replicability of regional parameter distributions and task maps.

### Replicability of mqBOLD parameter values within and across scanners and protocols

Replicability was assessed by comparing grey-matter mqBOLD parameters across five independent datasets: three acquired with an identical protocol on the same scanner (DS1–3), one on a different vendor’s scanner with partly different sequences (DS4), and one at a different site, with a different vendor’s scanner and with a separately optimized protocol (DS5).

After correcting for sex, age and scan time, the datasets differed significantly in all parameters: CBV (only datasets 1-4) (ANCOVA, F(3,88) = 20.87, p < 0.001), R2′ (F(4,97) = 60.80, p < 0.001), OEF (F(4,97) = 9.97, p < 0.001), CBF (F(4,97) = 84.05, p < 0.001) and CMRO_2_ (F(4,97) = 26.94, p < 0.001). All five effects remained significant after Holm correction across parameters.

Post hoc tests showed that DS1-3 did not differ in CBV, R2′, CBF or CMRO_2_ (all p_Holm ≥ 0.33). Adjusted means were 32.5–35.4 ml/100 g/min for CBF and 119–127 µmol/100 g/min for CMRO_2_. For OEF, DS1 was slightly lower than datasets 2 (unadjusted Δ = 0.07, p_Holm = 0.047) and 3 (unadjusted Δ = 0.06, p_Holm = 0.049). DS4 had higher values than datasets 1–3 in CBV (unadjusted Δ = 0.69–0.86 %, all p_Holm < 0.001), R2′ (Δ = 1.76–2.09 s^−1^, all p_Holm < 0.001), CBF (Δ = 20.2–23.0 ml/100 g/min, all p_Holm < 0.001) and CMRO_2_ (Δ = 55.5–63.7 µmol/100 g/min, all p_Holm < 0.001). Its OEF was higher than in DS1 (p_Holm < 0.001) and DS3 (p_Holm = 0.049), but not DS2 (p_Holm = 0.10). DS5 did not differ from DS1–3 in R2′ or OEF (all p_Holm ≥ 0.08). However, its CBF was higher than in all other datasets (Δ = 41.6–44.4 ml/100 g/min vs. DS1–3; Δ = 21.4 vs. dataset 4; all p_Holm < 0.001). Its CMRO_2_ was consequently higher than in DS1–3 (all p_Holm < 0.001) and similar to DS4 (p_Holm = 1.00).

In summary, DS1–3, acquired with the same scanner and protocol, gave comparable values for all parameters apart from a small offset in OEF. DS4 and 5 deviated systematically: DS4 across nearly all parameters, and DS5 in CBF and, consequently, CMRO_2_ .

### Regional distribution of mqBOLD parameters and their replicability

#### Spatial replicability

Regional patterns were highly similar among DS1–3, which were acquired with the same scanner and protocol (ρ = 0.84–0.96 across all parameters, all p_spin,FDR < 0.01; Figure 2). They were moderately similar between these DS1-3 and dataset 4 (ρ = 0.48–0.73) and DS5 (ρ = 0.40– 0.70). The exception was CMRO_2_ in DS5, which did not correlate with DS1–3, and only weakly with dataset 4 (ρ = 0.30). R2′ was the most consistent parameter across all dataset pairs (mean ρ = 0.76), followed by CBV (0.74), OEF (0.64), CBF (0.63), and CMRO2 (0.47); see Fig. 2. As CBF and CMRO_2_ maps from DS5 showed the lowest correlations to other datasets, we plotted the distribution of CBF and CMRO_2_ on the brain surface of pooled DS1-3 versus DS5 in Fig. 2. Please note that DS1-3 comprises 80 subjects, all acquired on the same Philips scanner with a single-PLD, 2D-pCASL sequence, whereas DS5 only comprises 10 subjects, acquired on a different site with a Siemens scanner, using a multi-PLD 3D pCASL sequence.

**Figure 2.**
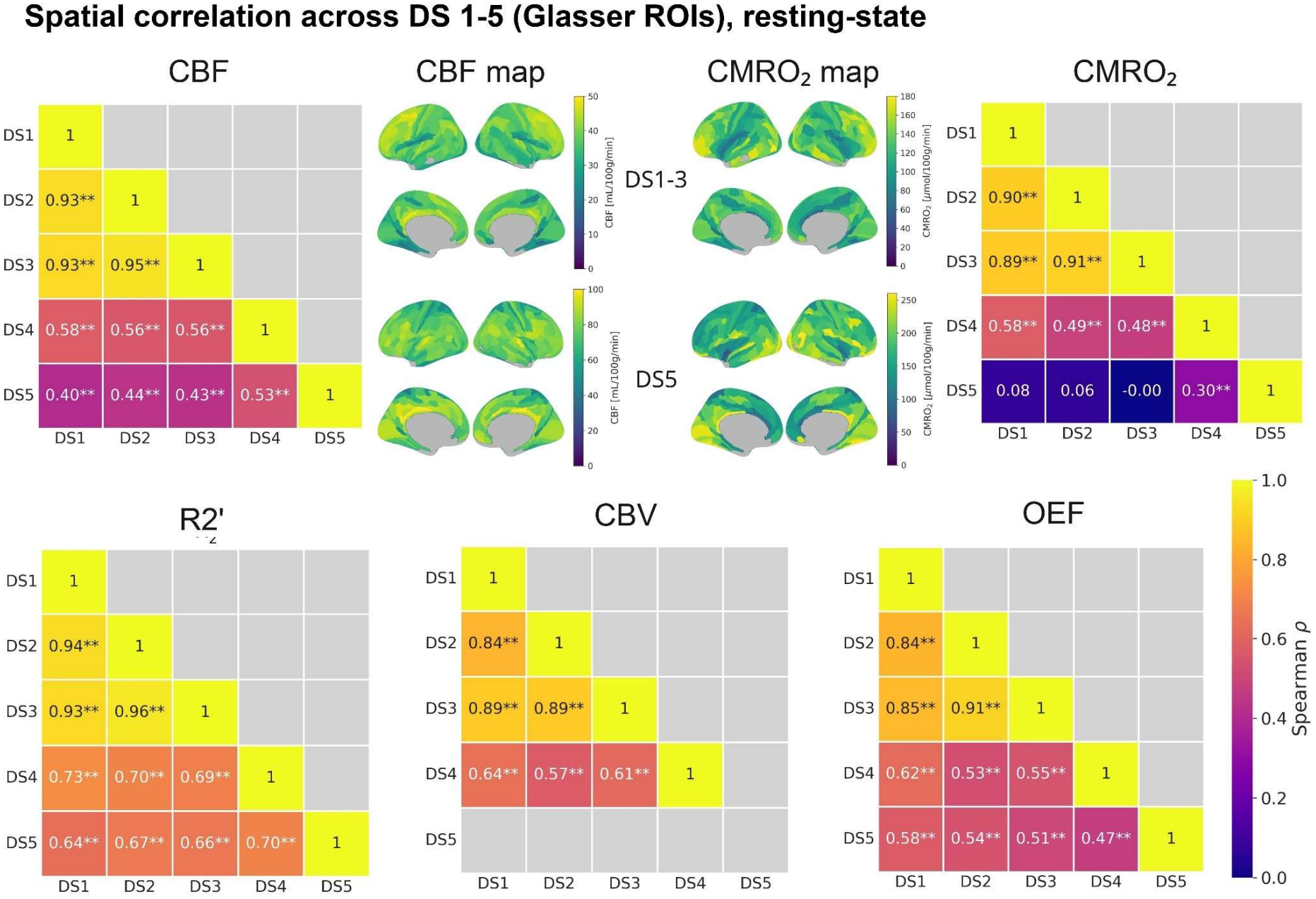
Spatial correlation (Spearman’s rho) across datasets, per parameter. Asterisks indicate significance from spin tests that account for spatial autocorrelation (1000 rotations), FDR-corrected across all comparisons: * p < 0.05, ** p < 0.01, *** p < 0.001. Brain surface maps illustrate the whole-brain distribution of CBF and CMRO2 across Glasser ROIs for pooled DS1-3 (upper row) and DS5 (lower row).

#### Within-session and across-session test-retest reliability

Test-retest reliability of baseline resting-state parameter maps was assessed by examining the absolute agreement of mqBOLD maps across repeated scans in DS2, where each subject underwent two scans per session on two separate days. This design enabled evaluation of both within-session and across-day reliability. We observed an excellent within-session test-retest reliability (ICC_W_ between 0.82 – 0.91) and modest to good between-day test-retest reliability (ICC_B_ between 0.54 – 0.68) for all parameters (CMRO_2_, CBF, OEF, and R2’) and across all gray-matter ROIs (Table 3 and Figure 3A).

**Figure 3.**
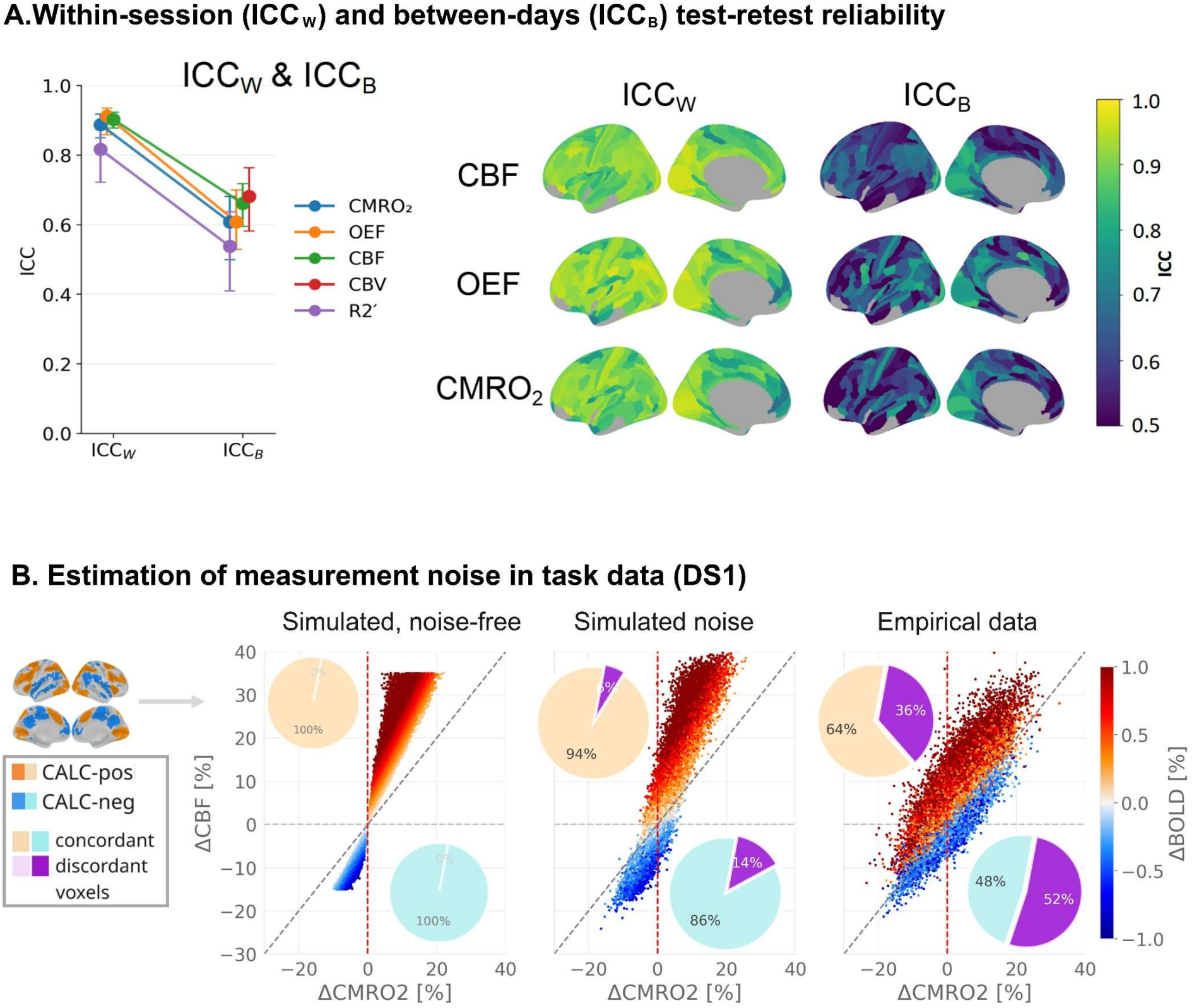
Median within-session (ICCw) and between-session (ICCB) reliability and ICC-based estimation of noise in task data. Displayed as a line plot (left, GM-median across dataset-2 subjects) and on the brain surface (GM-median per Glasser ROI).

**Table 2.** Average gray-matter values across cohorts. Mean ± standard deviation across subjects.

| **Dataset** | **CBV [%vol]** | **R2’ [m<sup>-1</sup>]** | **OEF [ratio]** | **CBF [ml/100g/min]** | **CMRO<sub>2</sub> [µmol/100g/min]** |
|---|---|---|---|---|---|
| **1 (N=30)** | 4.55 ± 0.30 | 5.12 ± 0.43 | 0.36 ± 0.04 | 32.3 ± 6.3 | 116.3 ± 19.6 |
| **2 (N=23)** | 4.55 ± 0.38 | 5.01 ± 0.31 | 0.37 ± 0.05 | 36.1 ± 7.2 | 129.0 ± 25.2 |
| **3 (N=27)** | 4.77 ± 0.26 | 5.05 ± 0.30 | 0.35 ± 0.03 | 36.7 ± 5.9 | 126.0 ± 19.0 |
| **4 (N=15)** | 5.24 ± 0.39 | 7.11 ± 0.67 | 0.45 ± 0.07 | 54.0 ± 10.2 | 182.8 ± 37.3 |
| **5 (N=10)** | Not available | 4.86 ± 0.62 | 0.36 ± 0.03 | 74.8 ± 12.4 | 183.5 ± 28.0 |

**Table 3.**
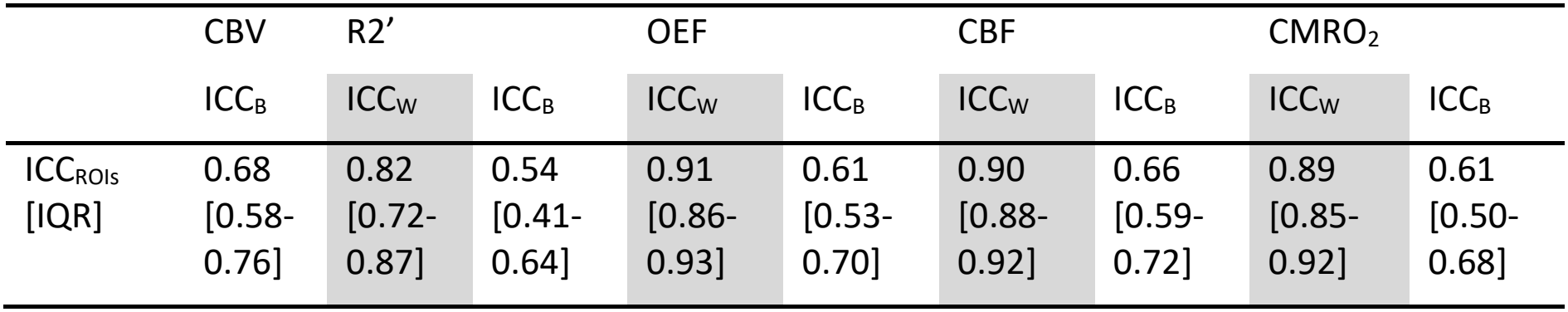
Within-session and across-day reliability of parameters across 23 subjects (dataset 2). Median and interquartile range [IQR] across valid gray-matter ROIs of the Glasser parcellation (Glasser et al., 2016). ICC_w_: within-session ICC, ICC_B_: between-session ICC.

#### Estimation of measurement noise under canonical neurovascular coupling

To test whether measurement error alone could explain the observed sign discordance between ΔBOLD and ΔCMRO_2_ described in (Epp, Castrillón, et al., 2026) (rest vs. calc in the supplements), we simulated a population in which every subject was canonically coupled (Davis model with positive n) for voxels with significant BOLD changes in DS1, separately for positive and negative BOLD regions (Figure 3B). In the “Empirical data”, the group-median ΔBOLD and ΔCMRO_2_ had opposite signs in 35.6% of positive-BOLD voxels and 52.2% of negative-BOLD voxels (40.6% overall). The “Simulated, noise-free” ground truth had 0% discordance by construction (median n = 2.7, 97.5th percentile 5.0; exact Davis solutions in all voxels). After adding measurement noise derived from the test–retest ICCs (see methods), the discordance reached on average 6.0% (95% interval 5.7–6.3%) in positive-BOLD and 14.2% (13.5–14.9%) in negative-BOLD voxels, when we also allowed for between-subject variability in response amplitude (CV = 0.20). In both domains, none of the 500 simulations reached the empirical rate: The empirical rates exceeded the simulated mean by 29.6 and 38 percentage points, that is, about 6-fold and 3.7-fold, respectively. As in the empirical data, simulated discordance was higher in BOLD-negative than in BOLD-positive voxels, but at a much lower level.

#### Replicability of task activations & BOLD-CMRO_2_ discordance

To test whether the task-related changes replicate in an independent dataset, we compared DS1 and DS5. Both contained task data (calculation task) in addition to resting-state data for all parameters (except CBV), but they differed in the number of participants, scanner type, and acquisition parameters. To determine if the main finding from our previous publication (Epp, Castrillón, et al., 2026) replicates, specifically, that we identified a significant number of voxels with discordant BOLD and CMRO_2_ task effects, primarily in regions where BOLD showed a negative response, we first ensured that the spatial pattern of the fMRI BOLD task effect (comparing calculation to rest) was consistent across the two datasets; for a visual inspection, see the thresholded task maps in Fig. 4A. We then calculated the percentage of discordant voxels within significant group-level BOLD areas (2^nd^ level GLM), i.e. voxels in which the direction of the BOLD and CMRO_2_ task effects differ (Fig. 3), analogous to the analysis in the original publication (Epp, Castrillón, et al., 2026). We found 6% discordance in BOLD-positive areas and 59% in BOLD-negative areas in DS5, compared with 36% and 52% in DS1. This difference in BOLD-CMRO_2_ coupling in negative versus positive BOLD regions is also apparent in individually defined BOLD-ROIs (1^st^ level GLM masks) in both DS1 and DS5 (Fig. 4B; Supplementary figures S3 in the original publication). In BOLD-positive ROIs, BOLD increased in both datasets (median +1.01% in DS1, +0.81% in DS5), together with significant increases in CBF (+10.0% and +17.2%) and CMRO_2_ (+6.4% and +13.0%) and a significant decrease in OEF (−3.6% and −2.9%). In BOLD-negative ROIs, BOLD decreased (−0.38% and −0.64%), whereas CBF decreased only slightly (−2.6%, n.s., in DS1; −5.1% in DS5, p < 0.05) and CMRO_2_ did not change significantly in either dataset (−0.9% and −1.1%); OEF tended to increase (+1.0%, n.s., in DS1; +3.0% in DS5, p < 0.05). The absolute amplitudes of task changes were larger in DS5 than in DS1 for CBF and CMRO_2_ in BOLD-positive ROIs (about 1.7- and 2-fold) and for BOLD in BOLD-negative ROIs (about 1.7-fold). Please note that in both datasets, the percentage of discordant voxels is higher in BOLD-negative regions, as reflected in small or non-significant decreases in CBF and CMRO_2_. Based on the assumption of similar BOLD-CBF coupling in BOLD-negative regions compared to BOLD-positive regions, ΔCBF and ΔCMRO_2_ are smaller than expected in BOLD-negative regions.

**Figure 4.**
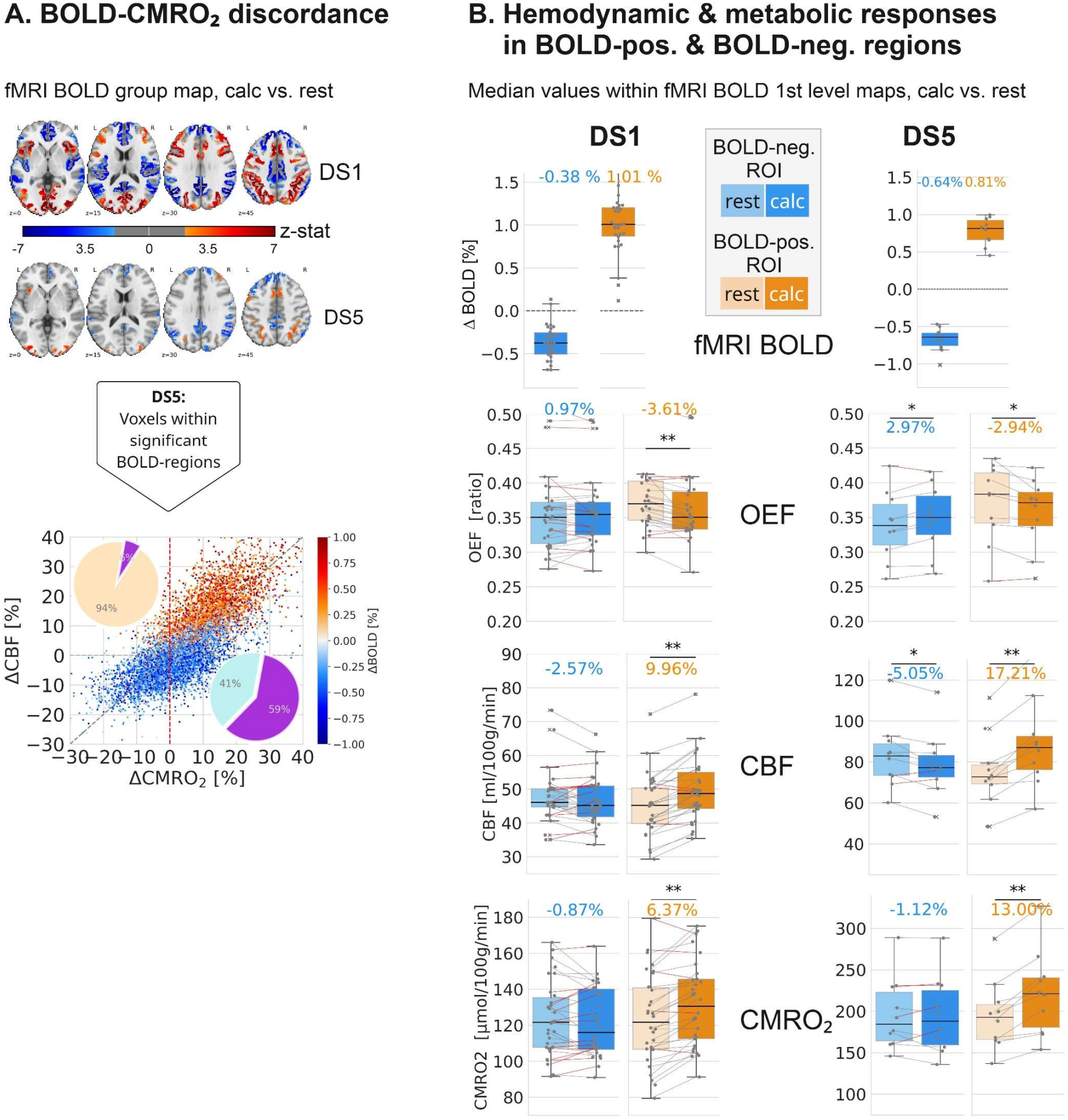
Comparison of task results from DS1 (Epp et al. (2026)) to task results of DS5, calculation (calc) versus resting-state (rest) conditions. **A**. 2^nd^ level GLM statistical maps (z>2) of DS1 (N=30) and DS5 (N=10). The thresholded DS5 group map was then used as a mask for CBF and CMRO2, plotted in the scatterplot below; median across all subjects per voxel, colors indicate ΔBOLD [%]. The pie plots summarize the ratio of discordant (violet) to concordant (light blue) voxels. **B**. Individual first-level BOLD contrasts were used as masks for OEF, CBF and CMRO_2_, separately for BOLD-negative (blue) and BOLD-positive (orange) ROIs. Boxplots show median values across subjects, dots are single subjects. Gray lines connect values obtained from individual subjects, red lines indicate subjects where the sign of ΔCBF and ΔCMRO2 deviates from the expected direction. * p<0.05, **p<0.001, paired t-tests.

## DISCUSSION

To evaluate mqBOLD-derived maps as quantitative markers of energy metabolism, we asked how much of their variance reflects physiology and how much reflects measurement or acquisition. We compared the regional cortical distribution of OEF, CBF and CMRO_2_ from five independent datasets that partly differed in scanner and acquisition parameters, and assessed variability at three levels: replicability across independent cohorts with an identical set-up (DS1–3), test–retest reliability within the same participants (DS2), and robustness across scanners and sequence choices (DS4 and DS5). We also estimated measurement noise to assess whether the task findings of our previous study (Epp, Castrillón, et al., 2026) can be explained by measurement error or are replicable in a different cohort and scanner, using different protocol parameters.

Replicability across independent cohorts depended on the acquisition. DS1–3, which shared the exact setup, scanner, and protocol, gave comparable absolute values (all p_Holm ≥ 0.33) and highly similar regional patterns (ρ = 0.84–0.96), except for a small OEF offset in DS1 (p_Holm = 0.047–0.049) that cannot be attributed to a single factor. Robustness across scanners was lower, and the deviations point to the pipeline rather than physiology. DS4 (from a different vendor, with partly different sequences) showed higher values across almost all parameters. Higher R2′ and, consequently, OEF and CMRO_2_ values can be partly attributed to the 2D turbo spin-echo sequence used for T2 mapping, in which stimulated echoes from imperfect slice profiles overestimate T2, whereas 3D-GraSE reduces this bias (Kaczmarz et al., 2020). The systematically higher CBF values in dataset 4 are most likely due to differences in the background suppression pulses. Dataset 5 (different site and vendor, separately optimized protocol) matched datasets 1–3 in R2′ and OEF. Similar OEF can be partly explained by using the CBV-average map of DS1 to calculate OEF in DS5, but it also suggests that T2 and T2* relaxation times were comparable across vendors and similar sequences. The average CBF of DS5 was 42–44 ml/100 g/min higher, and CMRO_2_ rose with it. Likely contributors are multi-delay 3D pCASL with model-based quantification rather than single-delay 2D pCASL, and higher resolution, which reduces partial volume effects. Spatial similarity across datasets followed two patterns. Along the calculation chain, similarity decreased from R2′ (mean ρ = 0.76) to OEF (0.64) and CMRO_2_ (0.47), as each derived parameter inherits the errors of its inputs. CMRO_2_, which is also the product of OEF and CBF, accumulates the errors of both. CBV (mean ρ = 0.74) and CBF (0.63) were measured directly, and CBF similarity was lower than that of R2′ and CBV across datasets, but not within datasets 1–3, where the pCASL protocol was identical. This suggests that the lower CBF similarity reflects the pCASL protocol, which differed most between datasets 1–3 and dataset 5, rather than a general limitation of ASL. Absolute comparisons across sites therefore require harmonized protocols.

Within-session reliability was excellent (absolute agreement, ICC(2,1) = 0.82–0.91) and between-day reliability modest to good (0.54–0.68). This is higher than the average between-day test-retest reliability of task-based fMRI BOLD, which showed only poor overall reliability with (ICC(3,1) = .397) in a meta-study (Elliott et al., 2020), even though this type of ICC tracks the consistency of measures between sessions rather than absolute agreement, and is thus in general higher. Compared with positron-emission tomography (PET) in a simultaneous PET–MRI study (Rischka et al., 2021), the PET influx constant was more reliable across days than our CMRO_2_ parameter (0.88 versus 0.61), whereas ASL-CBF was comparable; yet here again ICC(3,1) was used instead of absolute agreement. A recent qBOLD study that computed the test-retest ICC of OEF reported slightly higher values (0.7, ours: 0.61) (Lee et al., 2024), but their estimate is less conservative, because it was computed on the whole-brain gray-matter average rather than within small ROIs. Because our ICC(2,1) was computed per Glasser region, these values are conservative relative to larger ROI, network, or whole-brain averages. To our knowledge, ours are the first test–retest estimates for mqBOLD-derived R2’, OEF and CMRO_2_. Part of the between-day variability is likely physiological, since circadian rhythm, sleep and caffeine modulate cerebral blood flow and metabolism (Csipo et al., 2023; Buxton et al., 2008).

The ICC indicates how reliably subjects can be distinguished from one another, and, combined with the between-subject standard deviation, yields the standard error of measurement, which quantifies the precision of individual values and provides the noise estimates for our simulation. In response to our previous work (Epp, Castrillón, et al., 2026), and DS1 in this paper, a recent preprint (Goltermann et al., 2026) states that the observed BOLD–metabolism discordance largely reflects statistical uncertainty in CMRO_2_ estimates rather than widespread physiological sign reversal. In their paper, they estimated variability in ΔCMRO_2_ across participants and concluded that 77.2% of voxels did not show statistically reliable metabolic changes and thus no conclusion about their sign can be made. While it is true that CMRO_2_ shows large between-subjects variation, the test-retest data we report here show that these between-subjects differences are highly reliable within the same session. This means that non-significant ΔCMRO_2_ changes in regions of significant BOLD change are non-negligible evidence for absence of metabolic changes, rather than non-interpretable signals.

Our goal was therefore to estimate realistic measurement noise in DS1 for the calc versus rest contrast, acquired within the same session for each subject, based on within-session voxel-wise ICCs. We started with the assumed ground truth of canonical neurovascular coupling across all brain regions to ask the question of whether measurement noise alone can explain ΔBOLD-ΔCMRO_2_ discordance. We simulated a population in which every subject exhibited this coupling (quantified by the Davis model), then added noise based on the test–retest ICCs. The simulated discordance was 6.0% in BOLD-positive and 14% in BOLD-negative voxels. It was higher in BOLD-negative voxels, as in the empirical task data from DS1 (36% and 52% for BOLD-positive and BOLD-negative voxels) and from DS5 (6% vs. 59%), because smaller changes are more easily overwhelmed by noise, but none of 500 simulations reached the empirical rates by far. Measurement errors therefore do not explain the discordance. Our second goal was to replicate our previous findings in a small pilot dataset (DS5) on a different scanner, using a different, optimized protocol. We specifically wanted to test whether our previous findings (Epp, Castrillón, et al., 2026) could have been influenced by non-matching voxel resolutions, especially between the T2/T2* and pCASL sequences (previous study: 2×2×3.3 and 3.28 × 3.5 × 6.0 mm^3^, respectively;, DS5 protocol: 2×2×2.2/2.4 and 4×4×4.4 mm^3^, pCASL interpolated at the scanner to 2×2×4.4 mm^3^) and consequently by partial volume effects, and additionally by non-ATT corrected CBF mapping due to only one post-labeling delay in DS1. Yet, DS5 dataset showed a similarly high rate of discordant voxels (59%), foremost in BOLD-negative regions. However, we also acknowledge the lower rate of discordant voxels, at 6%, among BOLD-positive regions, which falls within the range of measurement noise. Additionally, we could reproduce the findings from DS1 in DS5 for individual 1st-level BOLD-GLM masks in that we did not find significant CMRO_2_ decreases despite large BOLD decreases: If the coupling observed in BOLD-positive regions applied symmetrically, BOLD-negative regions should show CBF and CMRO_2_ decreases scaled by the BOLD amplitude (DS1: −3.7% and −2.4%; DS5: −13.6% and −10.3%). Observed CBF decreases were smaller (−2.6% and −5.1%), and CMRO_2_ decreases were almost absent (−0.9% and −1.1%), while OEF increased as expected (+1.0% and +3.0%). Negative BOLD signals thus coincided with only a slight reduction in flow, non-significant in DS1, leading to largely preserved metabolism, so BOLD–CMRO_2_ coupling was asymmetric between positive and negative responses.

In general, BOLD-negative regions showed a high percentage of discordant ΔBOLD–ΔCMRO_2_ coupling that could not be explained by measurement noise alone and was replicated in a different cohort on a different scanner with an optimized protocol. Even though the optimized pCASL sequence showed larger effects in general - CBF and CMRO_2_ increases were nearly twice as large in DS5 compared to DS1 - the larger effect size did not affect the discordance levels in BOLD-negative regions. A negative BOLD signal can thus arise mainly from preserved CBF, or modest CBF reduction, with preserved metabolism and an increase in OEF, without a substantial decrease in CMRO_2_. Similarly to these findings, two other papers found preserved or increased glucose metabolism in DMN-ROIs via functional PET during working-memory tasks, alongside decreased BOLD signals (Blazey et al., 2026; Stiernman et al., 2021). This finding calls into question the interpretation of negative BOLD changes as decreases in brain activity, when CMRO_2_ remains largely preserved.

Several limitations apply. Dataset membership is also confounded by scanner, protocol, site, and participant preparation; dataset 5 was small and lacked CBV and blood measurements. Although the optimized pCASL sequence in DS5 features a higher resolution than in DS1, the resolution is still not optimally matched between CBF and T2/T2*, and partial volume effects can still affect the final CMRO_2_ maps and thus task changes. The simulation covers random error in CBF, OEF, and BOLD only, and it assumes that noise estimated at rest applies to the task, that CBF and OEF noise are independent, and that coupling follows a fixed prior. Errors shared across the pipeline are not covered. OEF and CMRO_2_ derive from the same ΔR2′ and CBF, so their errors are correlated, and CBV-related bias can shift CMRO_2_ systematically. The replication in dataset 5 does not exclude such errors, because it used the same pipeline and the CBV map of dataset 1.

In summary, mqBOLD maps show excellent test-retest reliability within a session and modest-to-good reliability across days. Absolute values and regional patterns replicate across cohorts with a constant setup, whereas absolute CBF and CMRO_2_ across sites depend on the acquisition. Using empirical noise estimates, we showed that the decoupling of ΔBOLD and ΔCMRO_2_ in BOLD-negative regions is not explained by measurement noise and could be replicated in an independent dataset. This once again underscores that negative BOLD signals may not reflect decreases in brain activity and illustrates that the BOLD signal alone cannot distinguish hemodynamic from metabolic origins. Our findings support mqBOLD as a reliable tool for quantifying hemodynamic and metabolic signals, especially in patient groups where such alterations may be the primary focus.

## ACKNOWLEDGEMENTS

We would like to acknowledge support from the European Research Council (ERC) under the European Union’s Horizon 2020 research and innovation program (ERC Starting Grant, grant no. 759659) (grant to VR) and the Deutsche Forschungsgemeinschaft (DFG, German Research Foundation) – project number 563563598 (grant to CP).

